# ALS-associated mutations in FUS induces disruptions in dynamic residue communication networks and ligand-binding pockets, influencing FUS-TNPO1 recognition

**DOI:** 10.64898/2026.12.22.776299

**Authors:** Prashasti Sinha, Ranjit Prasad Bahadur

**Affiliations:** Computational Structural Biology Lab, Department of Bioscience and Biotechnology, Indian Institute of Technology Kharagpur, Kharagpur, West Bengal 721302, India; Bioinformatics Centre, Department of Bioscience and Biotechnology, Indian Institute of Technology Kharagpur, Kharagpur, West Bengal 721302, India

**Keywords:** Nuclear import, FUS-TNPO1 complex, Amyotrophic Lateral Sclerosis, molecular simulations, binding hotspots, AI-guided drug design

## Abstract

Nuclear import of FUS (fused in sarcoma) is mediated by Transportin-1 (TNPO1) through the recognition of the nuclear localisation signal (NLS) in FUS. Mutations in the NLS domain are associated with impaired nuclear import, resulting in the cytoplasmic accumulation of FUS, causing amyotrophic lateral sclerosis (ALS). How individual pathogenic mutations influence long-range molecular communication and alter the ligand-accessible environments of FUS-TNPO1 communication networks remains elusive. In this study, we examine the effects of three ALS-associated mutations (R521C, R521H and P525L) in FUS-TNPO1 recognition using an integrated computational framework. Each of these mutations induces distinct changes in protein dynamics and residue communication networks. R521C exhibits distinct communication patterns of FUS-TNPO1 recognition compared to R521H. P525L shows temporary losses and subsequent recovery of mutation-to-interface connectivity across different time periods. Random Forest classifier distinguishes four molecular states, with residue flexibility and correlated motions emerging as significant distinguishing features. Integrated communication networks, energetics and interface analyses identify mutation-associated hotspots, while pocket analysis reveals changes in the shape and accessibility of selected TNPO1 regions. Molecular docking identifies epigallocatechin gallate (EGCG) as a potential ligand for TNPO1 regions across the mutants. Subsequent ligand-bound MD simulations provide insights into the structural stability and dynamic behaviour of the EGCG-bound complexes. Our findings suggest that these mutations influence the molecular communication networks underlying FUS-TNPO1 recognition. Such changes may lead to cytoplasmic accumulation of FUS and disruption of nuclear functions in RNA processing and regulation.

## 1. INTRODUCTION

Fused in sarcoma (FUS) is a multifunctional RNA/DNA-binding protein that belongs to the FET (FUS, EWSR1 and TAF15) family (Neumann et al., 2012). FUS plays important roles in transcriptional control, RNA processing and transport (Sama et al., 2014). Structurally, FUS comprises several distinct domains, including a low-complexity domain, an RNA recognition motif (RRM), a zinc-finger domain and a C-terminal nuclear localisation signal (NLS) domain (Deng et al., 2014). Under physiological conditions, FUS is mostly located in the nucleus and maintains neuronal equilibrium. Nuclear import of FUS is facilitated by Transportin-1 (TNPO1), a Karyopherin-β2 (Kapβ2) family of protein, which identifies unconventional proline-tyrosine nuclear localisation signal at the C-terminus of FUS (Baade et al., 2021; Moens et al., 2025). Pathogenic mutations in *FUS* are linked to familial amyotrophic lateral sclerosis (ALS), a progressive neurodegenerative condition marked by the degeneration of motor neurones (Moens et al., 2025). ALS-causing mutations including R521C, R521H and P525L disrupt this recognition (Groen et al., 2013). Impaired nuclear import facilitates the cytoplasmic buildup of FUS and contributes to disease-related pathophysiology (Niu et al., 2012; Yoshizawa et al., 2018).

Protein recognition is a dynamic process in which residues distant from a mutation site can influence molecular interactions through coordinated motion, transient contacts and interconnected residue networks (Doshi et al., 2016). Molecular dynamics (MD) simulations offer a framework for investigating mutation-dependent conformational ensembles, flexibility and interaction patterns. Previous studies of FUS-TNPO1 reveal mutation-related alterations in conformational sampling, residue flexibility, residue-interaction networks and energetic factors (McCaig, 2025; V. M. et al., 2026). Structural studies established the recognition mechanism of the FUS PY-NLS by TNPO1 (Baade et al., 2021; Niu et al., 2012; Z. C. Zhang & Chook, 2012). Basu et al., (2022) have also demonstrated that the P525L mutation disrupts native interactions at the FUS-TNPO1 interface and alters the overall organisation of the complex. They further reported changes in its characteristic spring-like motion, which is associated with nuclear transport. Further, R521C and R521H mutations weaken FUS-TNPO1 binding through mutation-associated changes in intermolecular interactions (Swetha et al., 2017). In addition, Yoshizawa et al., (2018) showed that TNPO1 interacts with multiple regions of FUS and suppresses its phase separation, highlighting the broader role of this receptor in regulating behaviour of FUS. Although previous structural and computational studies have provided valuable insights into the molecular basis of FUS-TNPO1 recognition, the effects of specific ALS-associated mutations on the binding interface and underlying molecular mechanisms of impaired nuclear import remain elusive.

In this study, we integrate MD simulations, residue interaction network, AI-based classification and energetic assessments to investigate how ALS-associated FUS mutations influence FUS-TNPO1 recognition. Dynamic pocket analysis, molecular docking and ligand-bound MD simulations are used to investigate mutation-specific ligand-binding characteristics. The results show distinct mutation-specific communication patterns while preserving the overall FUS-TNPO1 recognition framework. Mutant R521C redirects communication towards TNPO1 residues R441 to E455. Whereas, R521H favours an alternative pathway involving residues N716 to T720. In contrast, mutant P525L displays temporally variable mutation-to-interface communication between connected and disconnected states. Random Forest (RF) model distinguishes four molecular states with 90.62% accuracy and a macro-F1 score of 90.51%. Residue flexibility and correlated motion are the primary distinguishing features to identify different molecular states. We identify mutation-associated hotspots by integrating dynamics residue networks and energetic analyses. These hotspots represent important regions involved in FUS-TNPO1 recognition and molecular communication. Their redistribution across mutants may affect TNPO1-mediated nuclear import of FUS. Dynamic pocket reveals mutation-dependent changes in the pocket size of TNPO1 and its accessibility. Further, we identify epigallocatechin-3-gallate (EGCG) as a potential drug candidate for all three mutants. These findings suggest that ALS-associated FUS mutations may affect the efficiency of TNPO1-mediated nuclear recognition through distinct changes in molecular communication, even when the overall protein complex remains in native conformation. Such mutation-specific changes provide a plausible mechanistic link between changes in FUS-TNPO1 interactions and impaired nuclear transport of FUS, which may contribute to its cytoplasmic accumulation manifested in ALS. The identification of mutation-associated hotspots in TNPO1 pockets also provides a basis for exploring strategies to modulate these interactions.

## 2. MATERIALS AND METHODS

### 2.1 Structure preparation and molecular dynamics simulations

Experimentally determined FUS-TNPO1 complex (PDB ID: 4FDD) (Z. C. Zhang & Chook, 2012) was taken from the Protein Data Bank (Berman et al., 2003). TNPO1 and C-terminal of FUS-NLS correspond to chain A (residues 1 to 836) and chain B (residues 837 to 856), respectively. Structure was prepared by removing crystallographic water molecules and non-essential heteroatoms, followed by the addition of hydrogen atoms. Three ALS-associated mutations, R521C, R521H and P525L were introduced into the FUS-NLS using PyMOL (Version 2.5.0, Schrödinger, LLC) (Schrödinger L., 2024). Wild-type (WT) and mutant complexes were subsequently prepared for MD simulations. The structural organization of WT and mutant complexes is illustrated in Fig. 1. In WT, FUS interacts with TNPO1 through its C-terminal NLS, with R521 and P525 positioned within the FUS binding region. Mutants R521C and R521H alter amino acid identity at position 521. Whereas, P525L replaces proline with leucine at position 525.

**Fig. 1.**
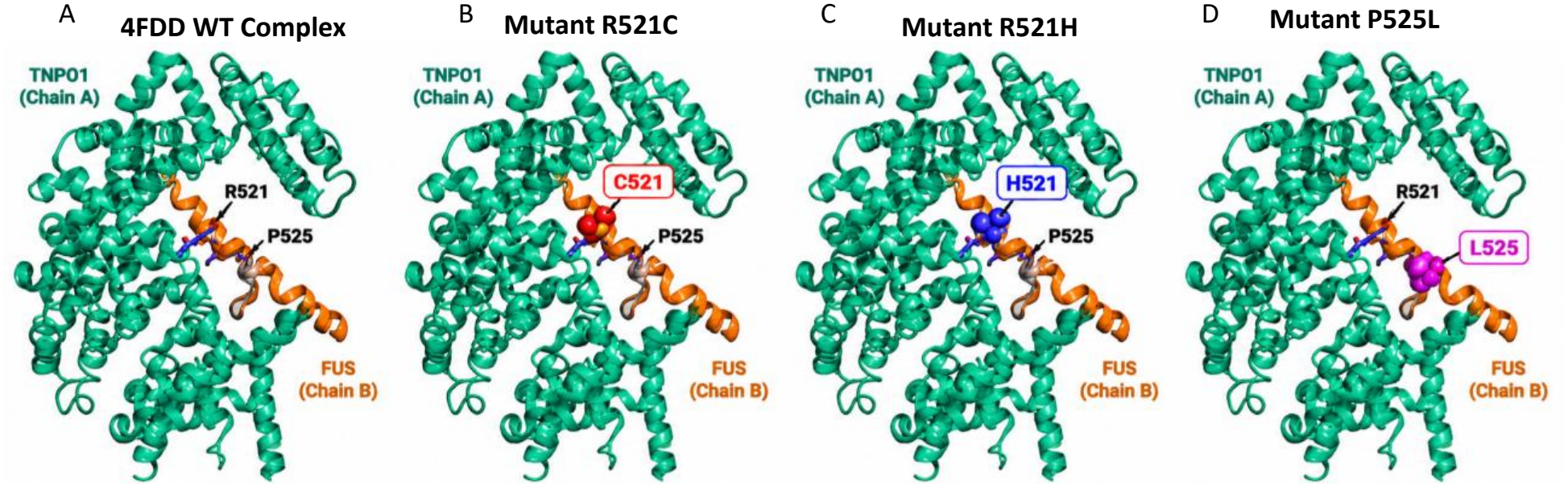
Structural organization of the FUS-TNPO1 complexes. (A) Wild-type (WT) FUS-TNPO1 complex, (B) R521C, (C) R521H and (D) P525L.

All-atom MD simulations were performed using GROMACS 2024.2 (Abraham et al., 2015) with the AMBER99SB-ILDN force field (Smith et al., 2015). Each complex was placed in a triclinic box with minimum solute-to-box-edge distance of 1.5 nm and solvated using TIP3P water model (Jorgensen et al., 1983). Sodium and chloride ions were added to neutralise the systems and maintain ionic concentration of 0.15 M. Energy minimisation was performed using steepest-descent algorithm until maximum force was below 1000 kJ mol^-1^nm^-1^. Systems were subsequently equilibrated under NVT conditions at 300 K using velocity-rescaling thermostat, followed by NPT equilibration at 1 bar using Parrinello-Rahman barostat (Parrinello & Rahman, 1981). Long-range electrostatic interactions were treated using particle-mesh Ewald method (Darden et al., 1993). While covalent bonds involving hydrogen atoms were constrained using LINCS (Hess et al., 1997). Production simulations for 1 μs were performed for each system using a 2-fs time step.

### 2.2 Conformational dynamics, structural stability and energy landscape

Structural stability and conformational behaviour of complexes were evaluated using trajectory-based analyses. Root-mean-square deviation (RMSD) was calculated to monitor structural changes, while residue-wise root-mean-square fluctuation (RMSF) was used to assess local flexibility. Radius of gyration (Rg) was calculated to examine the changes in overall compactness. Principal component analysis (PCA) was performed using the covariance matrix. The first two principal components (PC1 and PC2) were used to represent the conformational space sampled by each system. Two-dimensional free-energy landscapes (FEL) were constructed from these projections to identify dominant low-energy basins and mutation-dependent differences in conformational sampling.

### 2.3 Intermolecular interactions and binding energetics

Mutation-associated changes in FUS-TNPO1 interactions were examined using dynamic cross-correlation matrices (DCCMs), intermolecular contact and hydrogen-bond (H-bond) analysis. DCCMs were calculated to identify correlated and anticorrelated motions. Differential contact and correlation patterns relative to WT were also examined to identify changes associated with each mutation. Intermolecular contacts were identified using a heavy-atom distance cutoff of 5.0 Å. Contacts present in at least 50% of the sampled frames were classified as persistent. H-bonds were identified using gmx hbond (Abraham et al., 2015), with a donor-acceptor distance cutoff of 0.35 nm and donor-hydrogen-acceptor angle ≤ 150°. Solvent-accessible surface area (SASA) and minimum intermolecular distances were calculated to assess the FUS-TNPO1 interface. Total binding free energies were evaluated using molecular mechanics/Poisson-Boltzmann surface area (MM/PBSA) (Kollman et al., 2000). Residue-wise energy decomposition was subsequently performed to identify residues contributing to the FUS-TNPO1 interaction.

### 2.4 Residue interaction and dynamic communication network

Residue interaction networks (RINs) were constructed with each residue represented as a node. An edge was introduced between two Cα atoms separated within 5 Å. Network topology was characterized using residue degree and betweenness centrality. Edges with DCCM value |*C_i_*_j_|≥0.60 were subsequently classified as dynamic communication edges. Each dynamic edge is inversely proportional to its correlation magnitude:

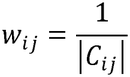

where, *C_ij_* is DCCM correlation between residues *i* and *j*. DCCM-derived correlations were incorporated into dynamic residue networks (DRNs) to investigate dynamic communications (Chatterjee et al., 2025, 2026; Venkatesan et al., 2026). Magnitude of residue-pair correlation was used to define communication edge weights. Strongly correlated pairs were assigned lower weights for shortest-path analysis. Communication pathways were evaluated between the mutation-associated FUS-NLS region and selected TNPO1 interface residues. Network properties, including interface residues and mean communication-path were compared across four systems. To examine the temporal consistency of these pathways, each 1 μs trajectory was divided into four consecutive 250 ns blocks. DRNs were independently reconstructed for each block. Connectivity of TNPO1 interface residues was evaluated to identify intermittent communication patterns. To examine the sensitivity of the network, the analysis was repeated using correlation thresholds ranging from 0.40 to 0.70.

### 2.5 Machine-learning classification and feature interpretation

Residue-level feature matrix was generated by integrating structural and network descriptors from four systems. The final dataset contains 3,424 samples representing 856 residue groups across WT, R521C, R521H and P525L. We have derived thirty-two model variables including RMSF, changes in RMSF (ΔRMSF), DCCM-derived features, changes in DCCM (ΔDCCM), RIN betweenness centrality and pathway frequency from the MD trajectories. RF classifier comprising 100 decision trees with a maximum depth of five was trained to distinguish four molecular states (Breiman, 2001; Lu et al., 2022). Five-fold cross-validation was performed using residue identity as a group variable. Model performance was assessed using accuracy, balanced accuracy and macro-F1 score. Permutation of significant features was used to evaluate the importance of individual features in the prediction model. SHapley Additive exPlanations (SHAP) analysis (Lundberg et al., 2020) was performed to interpret the model. Mean absolute SHAP values were used to assess global feature importance. Residue-level SHAP values were analysed to identify mutation-associated molecular features. To assess the contribution of communication-pathway for further classification, a second RF model was trained after removing pathway-frequency variables. Performance was compared with that of the complete model to distinguish predictive features from complementary network-derived descriptors.

### 2.6 Hotspot identification and dynamic pocket characterisation

Potential FUS-TNPO1 interface hotspots were identified by integrating four categories, namely AI-derived feature attribution, dynamic-network properties, persistent intermolecular interactions and residue-wise binding-energy. Residues supported by at least three independent categories were considered high-confidence hotspots. Resulting hotspot profiles were compared across WT and mutants. Dynamic pocket analysis was performed on MD-derived TNPO1 conformational ensembles using MDpocket (Schmidtke et al., 2011). Grid data were further processed to identify spatially connected regions in a pocket. Characteristics of each pocket were compared using grid-point counts, pocket-lining residue counts and changes in lining residues. Pocket similarity was assessed using the Jaccard index (Jaccard, 1912). Physicochemical composition of selected pockets was evaluated by classifying lining residues as hydrophobic, aromatic, polar, positively or negatively charged. These analyses were used to further characterise mutation-associated changes in pocket dimensions, accessibility and local environments.

### 2.7 Mutation-specific ligand screening, docking and ligand-bound MD simulations

A library of 40 candidate compounds was obtained for virtual screening using the Pharmit web server (Sunseri & Koes, 2016). Candidate structures were subjected to basic structural and docking-compatibility filtering before evaluation against mutation-specific dynamic TNPO1 pockets. Ligands were prepared using Open Babel 3.1.0 (O’Boyle et al., 2011) and molecular docking was performed using AutoDock Vina 1.2.7 (Trott & Olson, 2010). Docking poses were evaluated based on predicted docking score, pocket coverage, number of ligand atoms occupying the pocket, number of contacted pocket-lining residues and hotspot contacts. Based on these criteria, EGCG was selected for further investigation against R521C, R521H and P525L. These complexes were parameterised for MD simulations using the ACPYPE workflow (Sousa da Silva & Vranken, 2012) with AMBER99SB-ILDN force field. Following system preparation, energy minimisation and equilibration, 300 ns MD simulations were performed for each complex. Structural stability was evaluated using RMSD, RMSF and Rg. The ligand-bound trajectories were compared with apo (ligand-free) trajectories of WT, R521C, R521H and P525L.

## 3. RESULTS

### 3.1 Global conformational dynamics of the FUS-TNPO1 complex

The RMSD indicates that all four simulated systems maintain relatively stable structural conformations throughout the simulation (Fig. 2A and Table 1). However, differences in their conformational behaviour suggest that mutations influence the dynamic properties of the FUS-TNPO1 complex. The RMS distribution (Fig. 2B) exhibits substantial overlap, indicating that the WT and the mutant complexes retain broadly similar global conformational characteristics. Mutant R521C exhibits a relatively concentrated distribution, whereas P525L shows a broader distribution, suggesting differences in conformational sampling. The Rg (Fig. 2C) further demonstrates that the overall compactness of the complexes remains largely preserved. However, a comparatively higher Rg observed for R521H (3.78 ± 0.12 nm) suggests a relatively expanded conformation. The lower Rg of P525L (3.58 ± 0.13 nm) indicates a more compact structural organization. The RMSF (Fig. 2D) reveals residue-dependent variations in flexibility with pronounced fluctuations towards the C-terminal of FUS. Mutants R521C (0.93 ± 0.38 nm) and P525L (0.89 ± 0.39 nm) exhibit greater average residue fluctuations than WT (0.79 ± 0.33 nm). Mutant R521H (0.74 ± 0.29 nm) displays comparatively reduced fluctuations. This suggests that R521C and P525L are associated with enhanced conformational flexibility, while R521H exhibits a relatively restricted dynamic response. The increased flexibility in specific regions may influence local conformational adaptability of the complex. Additionally, it may affect the residue-level interactions. These observations indicate that although the mutations preserve overall structural stability and compactness of the FUS-TNPO1 complex, they induce distinct changes in their conformational flexibility and structural organization. Replicate results are provided in Supplementary Table S1.

**Fig. 2.**
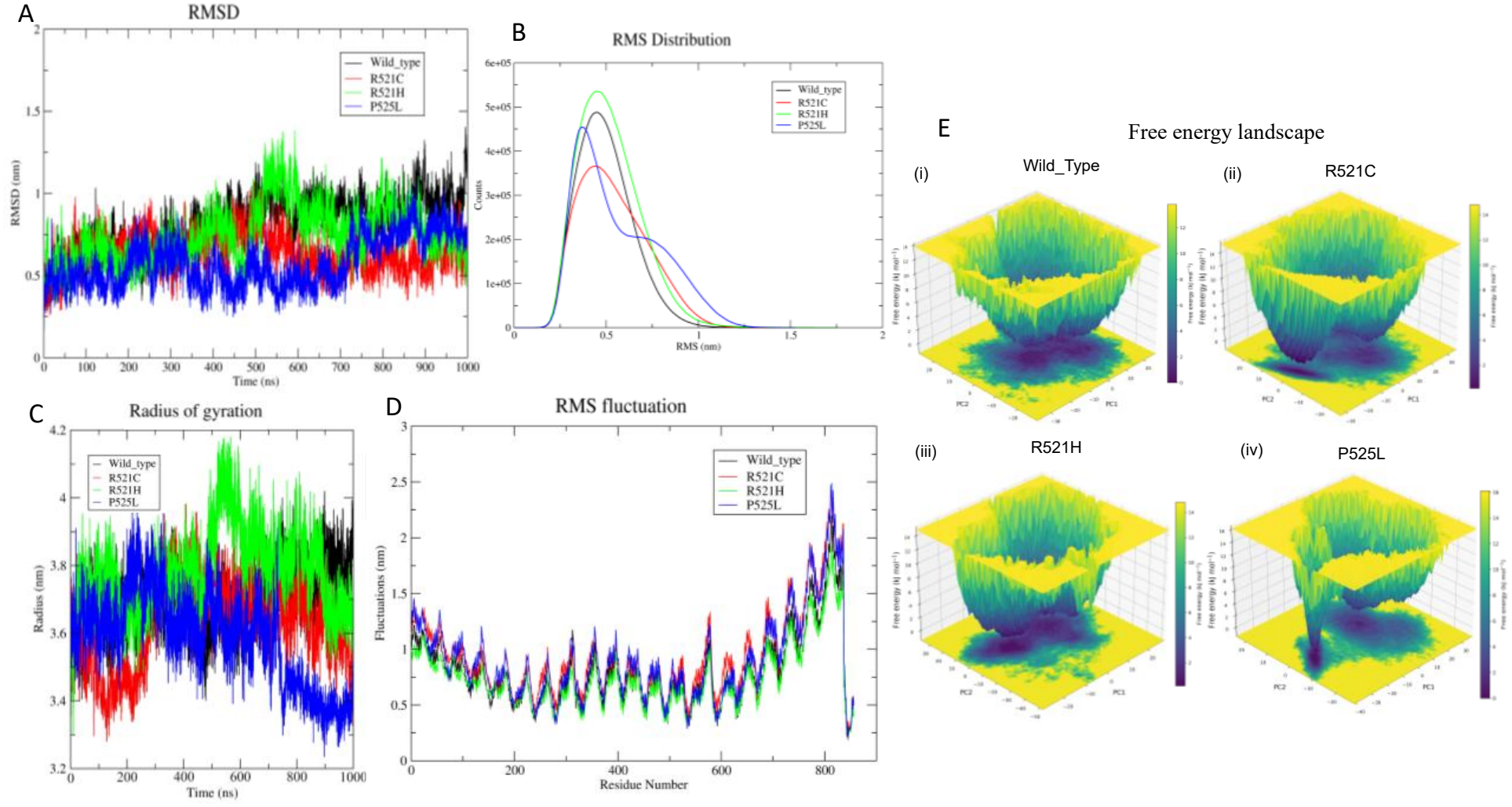
Comparative analysis of global conformational dynamics of WT and mutant FUS-TNPO1 complexes. (A) Backbone RMSD, (B) Distribution of backbone RMSD, (C) Radius of gyration, (D) Residue-wise RMSF and (E) Free energy landscapes.

**Table 1:**
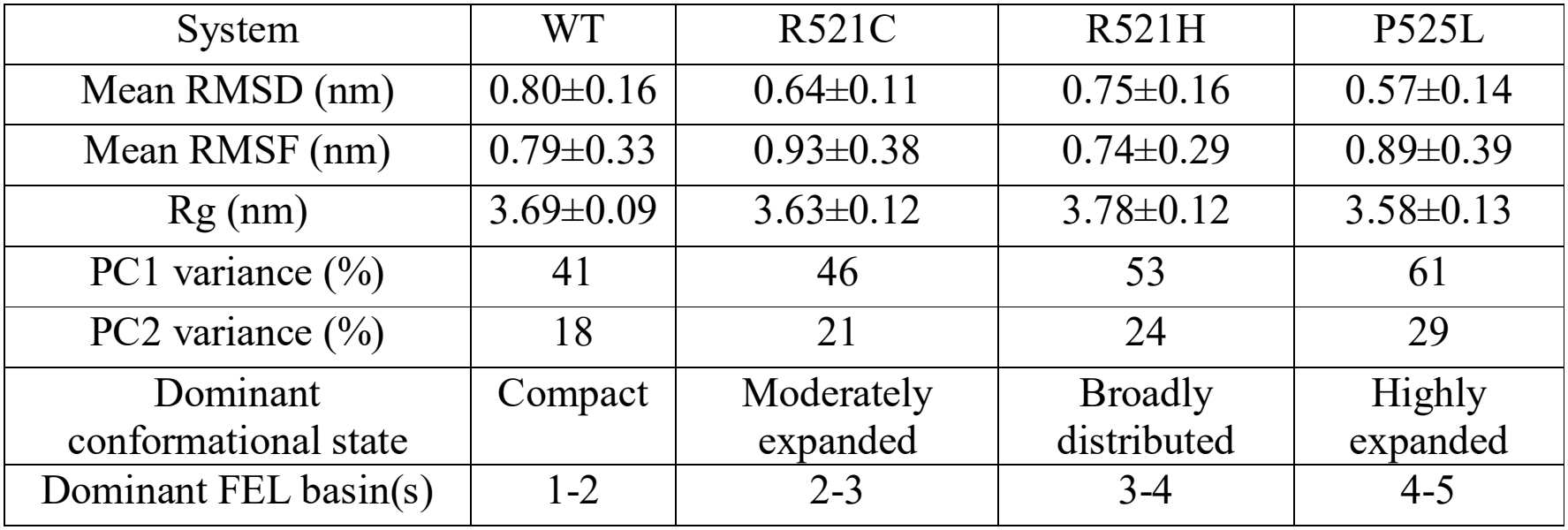
Comparative summary of global conformational and dynamic properties of WT and mutant FUS-TNPO1 complexes.

**Table 2:** Comparative summary of FUS-TNPO1 interface.

| System | WT | R521C | R521H | P525L |
|---|---|---|---|---|
| FUS interface residues | 25 | 24 | 25 | 24 |
| TNPO1 interface residues | 64 | 65 | 62 | 62 |
| Unique intermolecular contacts | 370 | 360 | 352 | 370 |
| Persistent residue pairs (>50% occupancy) | 108 | 105 | 106 | 105 |
| Mean persistent-pair occupancy | 0.872 | 0.897 | 0.894 | 0.897 |
| Median persistent-pair occupancy | 0.977 | 0.976 | 0.978 | 0.983 |
| Mutation-centered contact pairs | 26 | 30 | 27 | 27 |
| Mutation-centered TNPO1 residues | 26 | 29 | 26 | 26 |

The FEL reveals distinct mutation-dependent changes in the distribution of conformational energy of the FUS-TNPO1 complexes (Fig. 2E). The WT complex exhibits a relatively broad low-energy region with interconnected minima, suggesting sampling of a diverse ensemble of energetically favourable conformations. In contrast, R521C mutant displays a more localized and elongated low-energy basin, accompanied by additional shallow minima. This indicates redistribution of the conformational population towards distinct preferred states. Mutant R521H exhibits two prominent low-energy basins separated by a relatively higher-energy basin, suggesting the presence of multiple distinct conformational states within its sampled ensemble. Mutant P525L displays a pronounced, localized low-energy minimum alongside a broader surrounding energy basin, indicating sampling of a distinct conformational state. These differences suggest that three mutations differentially reorganize the conformational energy landscape of the FUS-TNPO1, exhibiting distinct patterns of conformational sampling relative to WT. This indicates that the mutations influence the distribution and accessibility of energetically favourable conformational states.

### 3.2 Dynamic cross-correlation, intermolecular H-bonds and interface analysis

The DCCM analysis reveals broadly similar patterns of correlated and anticorrelated motions across WT and mutant complexes, indicating that the overall dynamic coupling between residues is largely maintained (Fig. 3A). However, subtle differences in correlation intensity are observed among the mutants. Differential contact map further reveals localised gains and losses in residue contact occupancy in mutants relative to WT (Fig. 3B and Supplementary Fig. S1). Intermolecular H-bond occupancy (Fig. 3C) reveals distinct mutation-dependent changes in the FUS-TNPO1 interactions. WT exhibits the highest occupancy for most H-bonds, particularly K323-P855, K323-Y856 and R410-Y856 (∼31.4%-32.6%). However, the lowest occupancy (∼26.5%-28.4%) of these H-bonds is found in R521C. Further, occupancy reduces to 24.5%-25.5% for H-bonds involving C-terminal regions of TNPO1. H-bonds in R521H retain comparatively higher occupancies (29.6%-31.6%), particularly for K323-P855 and K323-Y856. While H-bonds involving R441-E853 show intermediate occupancy (28.6%). Mutant P525L exhibits intermediate occupancy for K323-mediated H-bonds (29.0%–30.1%), whereas interactions involving other TNPO1 residues show lower occupancy (26.9%). These results identify R521C as the variant with the greatest reduction in H-bond occupancy. Occupancy of H-bonds in R521H is comparable to that of WT. Despite these variations, minimum-distance distributions (Fig. 3D) remain comparable across all the systems with median FUS-TNPO1 distances of approximately 0.167 nm.

**Fig. 3.**
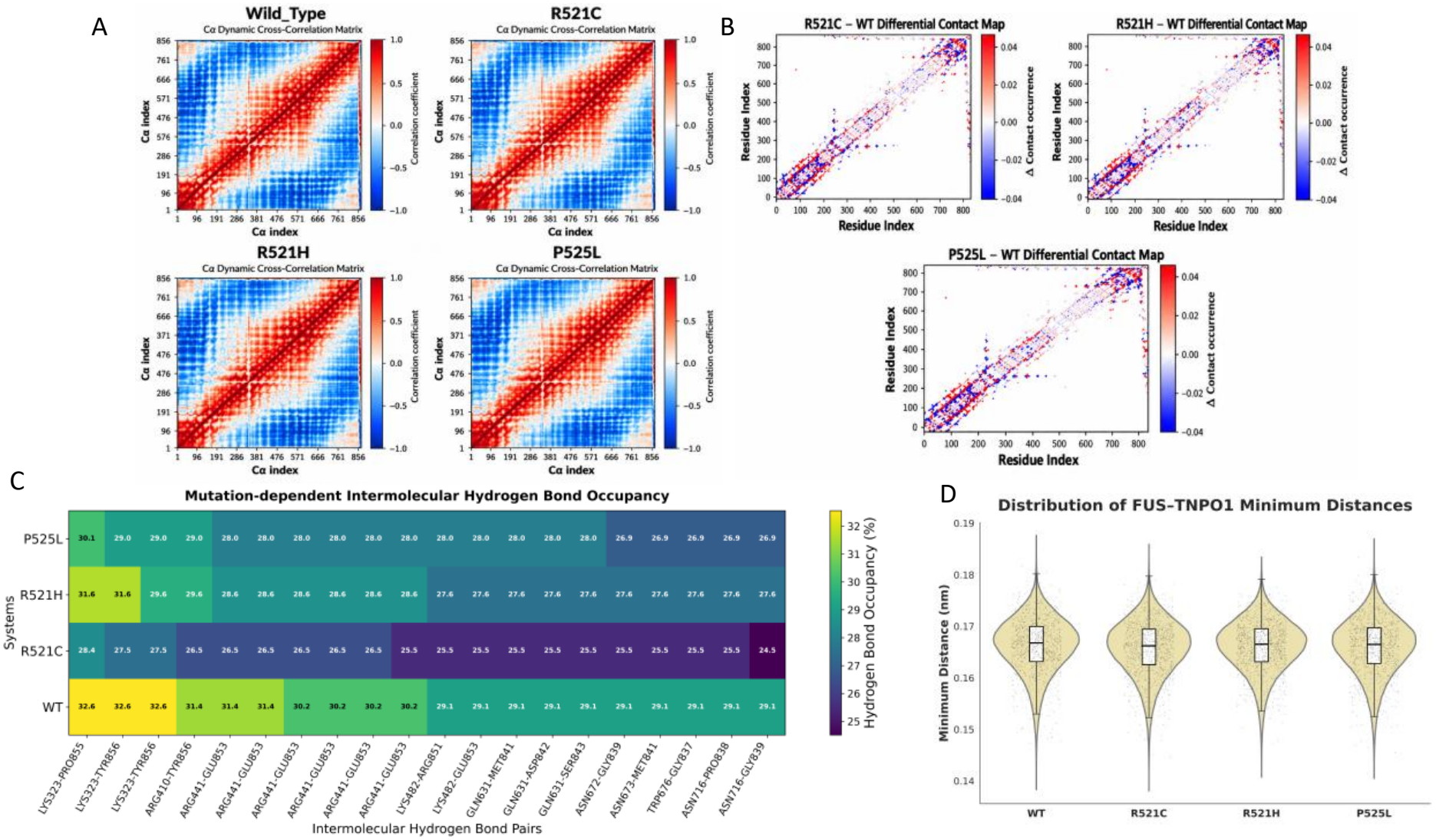
Comparative analysis of dynamic coupling and intermolecular interaction patterns in the FUS-TNPO1 complexes. (A) DCCMs for WT, R521C, R521H and P525L, (B) Comparative contact maps, (C) Intermolecular H-bonds occupancy FUS and TNPO1 across the four systems and (D) Distribution of minimum intermolecular FUS-TNPO1 distances.

The MM/PBSA analysis (Fig. 4A) identifies favourable energetic contributions of residues K840 to M841, R844, R848 and R851 to Y856 in FUS. Interface analysis (Fig. 4B) shows similar distribution, with a substantial contribution to the buried surface area by these residues. Multiple residues exhibit ΔSASA values of approximately < 1.5 nm2. Energy decomposition (Fig. 4C) shows favourable electrostatic and vdW contributions, which are opposed by unfavourable polar solvation energies. Contribution of non-polar solvation is comparatively lower to the overall binding energy. These results indicate that the principal FUS-TNPO1 interaction region remains conserved, while individual residue contacts and their energetic contributions undergo mutation-dependent redistribution.

**Fig. 4.**
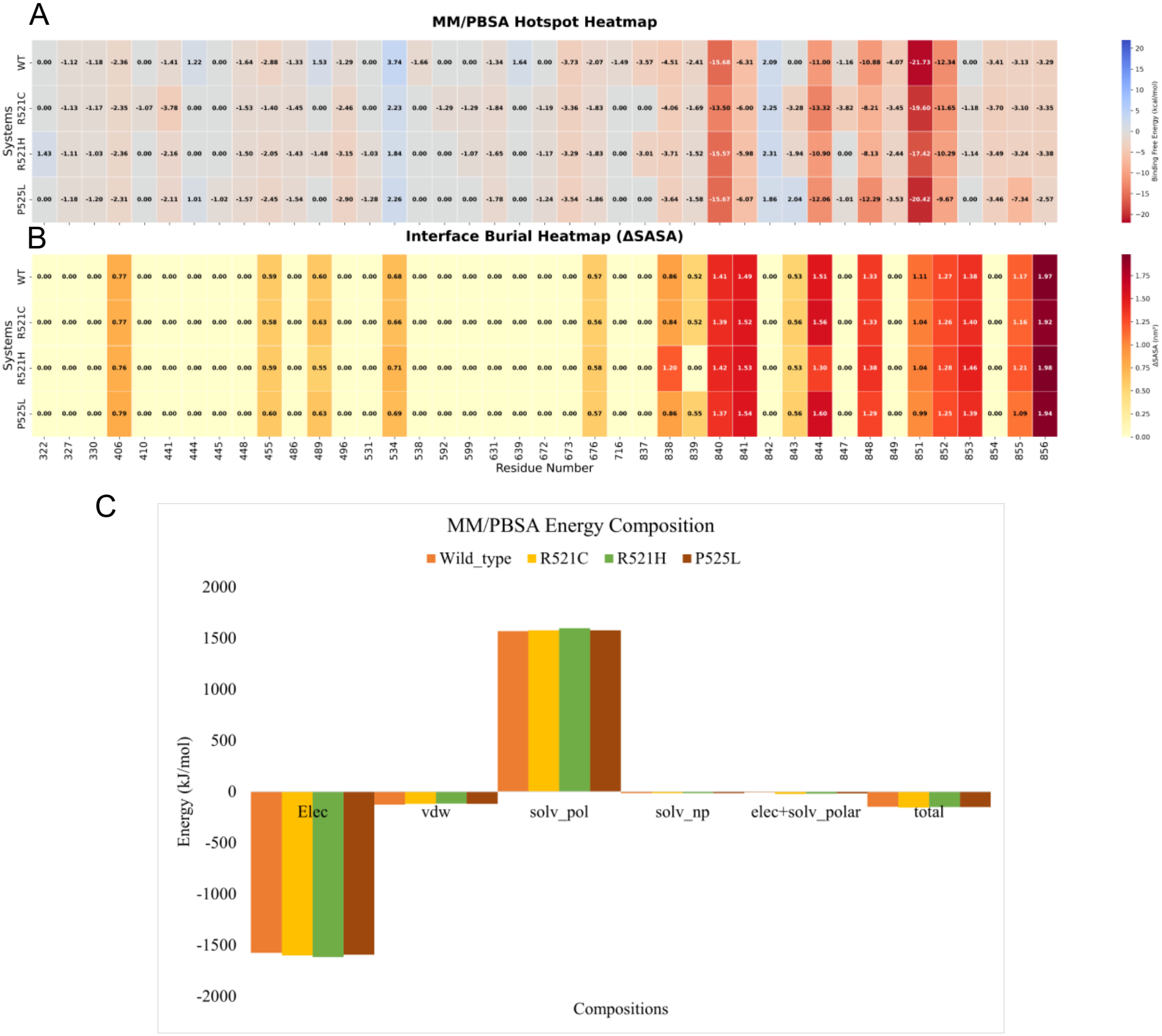
Comparative energetic and interface-burial characteristics of the FUS-TNPO1 complexes. (A) Residue-wise MM/PBSA energetic hotspot for WT, R521C, R521H and P525L, (B) Interface-burial profiles based on ΔSASA and (C) Comparison of the MM/PBSA energy components.

### 3.3 Residue interaction networks and mutation-dependent dynamic communication

The RIN analysis reveals mutation-dependent redistribution of betweenness centrality across FUS-TNPO1 complex (Supplementary Fig. S2). In WT, TNPO1 residues A328, G368, S402 and V442 to E455 exhibit relatively high betweenness centrality (∼0.48), identifying them as important network intermediates. A similar centrality pattern is observed in R521C mutant with high betweenness centrality (∼0.49). On the other hand, the betweenness centrality (∼0.34) of these TNPO1 residues decreases in R521H mutant, while FUS residues G515 to P525 show increased centrality (∼0.41). P525L exhibits a redistribution of RIN with betweenness centrality (∼0.51) increasing across FUS residues G515 to P525. Comparative analysis further highlights differences in distribution of network-central residues among the four systems.

The DRN analysis further identifies mutation-dependent communication pathways between FUS and TNPO1 interface regions (Fig. 5). In WT, mutation-centred region around FUS residues R521 to Y526 communicates with multiple TNPO1 residues K323 to D330, G368 to A369, S402 to T407, S448 to E455 and N716 to T720 (Fig. 5A). In R521C, communication pattern is redistributed towards TNPO1 residues K323 to D330, A445 to A451 and D489 to G492 (Fig. 5B). This indicates a shift in preferred communication routes relative to WT. Mutant R521H exhibits a distinct pattern involving TNPO1 residues D489, I508 to P513 and N716 to T720 (Fig. 5C), highlighting an alternative distribution of communication. In contrast, any persistent communication pathways connecting the mutation site to the interface in P525L are missing. Instead, prominent connections remain within the FUS region around residues R522, R524 and Y526 (Fig. 5D). Thus, RIN and DRN analyses reveal distinct mutation-associated changes in network organisation and dynamic communication. Mutant R521C and R521H favour different TNPO1 communication regions, while P525L exhibits greater temporal variability in mutation-to-interface connectivity.

**Fig. 5.**
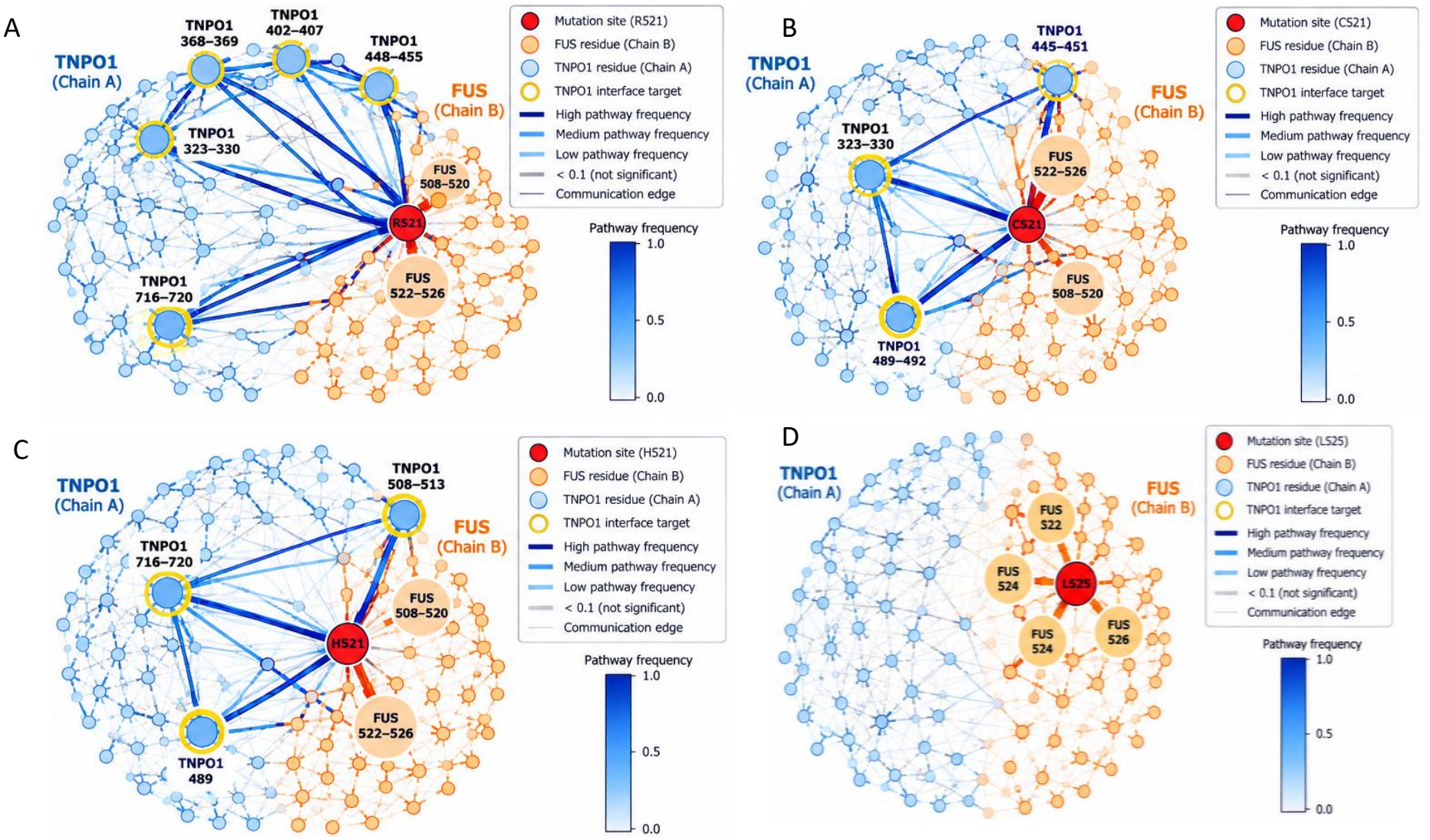
Mutation-specific dynamic communication networks linking FUS mutation sites to the TNPO1 interface. (A) WT communication network between FUS mutation-associated region and TNPO1 interface residues, (B) R521C communication network within TNPO1 R441-E455 region, (C) R521H communication network within TNPO1 N716-T720 region and (D) P525L communication network. Node size and edge characteristics represent network properties and pathway frequency.

### 3.4 Temporal robustness of mutation-to-interface communication networks

WT maintains connectivity to all 64 TNPO1 interface target residues with a mean communication-path of 53.911 (Table 3). R521C shows redistribution of communication towards TNPO1 residues R441 to E455, while connecting to all 65 interface targets with a lower mean communication-path of 39.898. R521H exhibits an alternative communication route involving TNPO1 residues N716 to T720, and connects to all 62 interface targets with a mean communication-path of 27.238. In contrast, a complete mutation-to-interface communication pathway is missing in P525L with none of the 62 TNPO1 interface targets reachable. This difference is also reflected in network organisation. We identify distinct communication phenotypes ranging from coherent communication in WT to redistributed communication in R521C, alternative routing in R521H and loss of complete mutation-to-interface connectivity in P525L. To determine whether these differences persist throughout the simulations, networks are further evaluated across four consecutive 250 ns temporal blocks (Supplementary Fig. S3 and Supplementary Table S2). WT maintains connectivity to all 64 interface residues across all four blocks with mean communication-path ranging from 31.18 to 57.98. Similarly, R521C retains connectivity to all 65 interface targets, although its mean communication-path varies considerably between 28.28 and 66.90. R521H also maintains connectivity to all 61 interface targets in each temporal block with relatively consistent mean communication-path ranging from 24.91 to 29.07. In contrast, P525L exhibits pronounced temporal variability. All 62 interface targets remain reachable during the first, third and fourth blocks with mean communication-path of 47.09, 46.81 and 54.82, respectively. However, the network separates into three connected components between 250 ns and 500 ns interval. Mutation-associated components contain 18 residues, resulting in a loss of connectivity to all 62 TNPO1 interface targets. Subsequent recovery of connectivity indicates that the communication network is intermittently disrupted rather than permanently disconnected. Thus, temporal analysis supports persistent communication in WT, R521C and R521H. However, P525L exhibits a distinct pattern of intermittent loss and restoration of mutation-to-interface connectivity.

**Table 3:** Comparative characteristics of mutation-to-interface dynamic communication networks.

| System | WT | R521C | R521H | P525L |
|---|---|---|---|---|
| Mutation node | 851 | 851 | 851 | 855 |
| Dynamic threshold \|DCCM\| | 0.6 | 0.6 | 0.6 | 0.6 |
| Structural edges | 1137 | 1144 | 1156 | 1152 |
| Dynamic edges | 1136 | 1142 | 1156 | 1151 |
| Components | 854 | 854 | 856 | 20 |
| Connected components | 2 | 2 | 1 | 2 |
| Mutation component | 854 | 854 | 856 | 20 |
| Reachable TNPO1 targets | 64 | 65 | 62 | 0 |
| Total interface target residues | 64 | 65 | 62 | 62 |
| Mean path cost | 53.911 | 39.898 | 27.238 | 0.000 |
| Dominant pathway (FUS and TNPO1) | FUS R521-Y526<br>TNPO1 K323-D330, G368-A369, S402-E455 | FUS R521-Y526<br>TNPO1 K323-D330, A445-E455 (redistributed via 446/449-451) | FUS P508-R521<br>TNPO1 N716-T720 | No complete mutation-to-interface pathway |
| Communication phenotype | Coherent mutation-to-interface communication | Redistributed communication through 441-455 | Alternative communication route through 716-720 | Loss of full-trajectory mutation-to-interface communication |

### 3.5 AI-based classification and SHAP interpretation of mutation-associated molecular features

Residue-grouped RF model distinguishes four molecular states with an accuracy of 90.6%, balanced accuracy of 90.6% and macro-F1 score of 90.5% across five-fold cross-validation (Supplementary Fig. S4A; Supplementary Table S3). Confusion matrix (Supplementary Fig. S4B) shows that the model correctly identifies all 856 WT samples (100%). Among the mutants, the model identifies 784 out of 856 R521C samples (91.6%), 812 out of 856 R521H samples (94.9%) and 651 out of 856 P525L samples (76.1%). Misclassification occurs in P525L and R521C, indicating overlapping dynamic features among these mutants. Feature-importance analysis identifies ΔRMSF as the strongest predictive feature, followed by negative DCCM and positive DCCM features (Supplementary Fig. S4C). Global SHAP analysis further confirms the contribution of ΔRMSF (0.142), negative DCCM (0.080), positive DCCM (0.051) and RIN betweenness centrality (0.030) to model prediction (Supplementary Table S3). Residue-level SHAP analysis further identifies mutation-associated features around the FUS-NLS region. In R521C, prominent contributions arise from R521, R522, E523, R524, P525 and Y526 of FUS with pathway-frequency of 1.0 (Table 4). In R521H, important contributions arise from E523, R524 and P525, as well as K511, an interface-associated residue. Mutation-centred SHAP contributions are observed for corresponding substituted residues with mean SHAP values of 0.030 for WT R521, 0.013 for C521, 0.023 for H521 and 0.025 for L525 (Supplementary Fig. S4D). Contribution of communication-pathway features to classification is assessed by removing pathway-frequency variables in ablation analysis. The model retains its predictive performance and shows slight improvement with accuracy, where the balanced accuracy increases to 91.3% and macro-F1 to 91.2% (Supplementary Figs. S4E and S4F; Supplementary Table S3). Following pathway-feature removal, ΔRMSF and DCCM-derived features remain dominant contributors to model prediction. Thus, indicating residue flexibility and correlated motions provides principal discriminatory information for classifying molecular states.

**Table 4:**
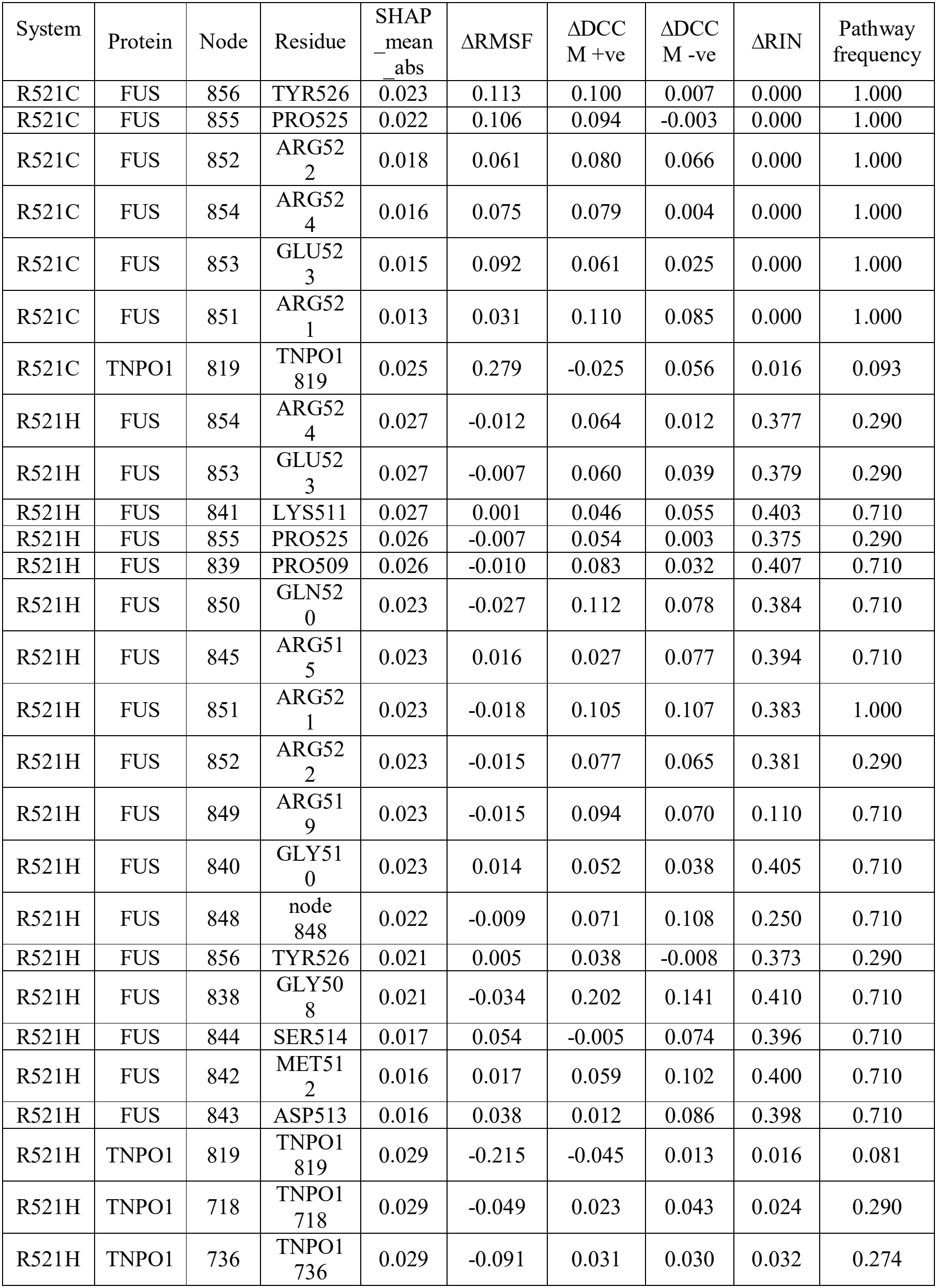
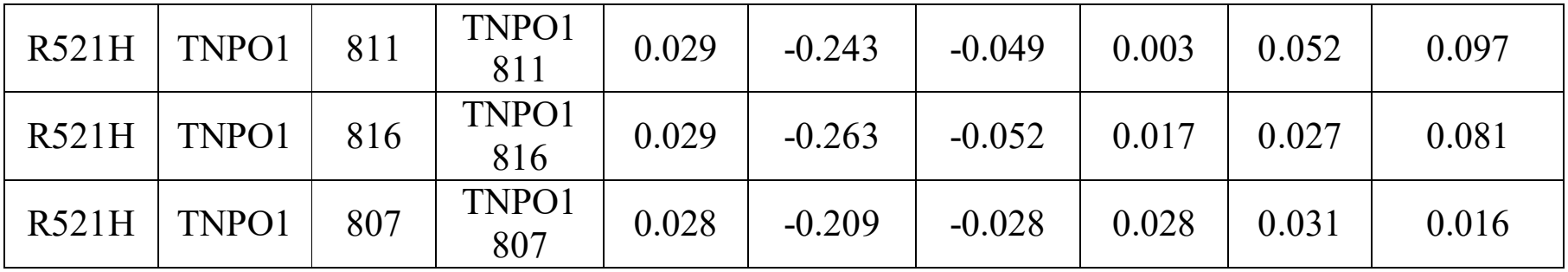
Residue-level SHAP-based molecular features associated with mutation-specific states.

| System | Protein | Node | Residue | SHAP_mean_abs | ΔRMSF | ΔDCCM +ve | ΔDCCM -ve | ΔRIN | Pathway frequency |
|---|---|---|---|---|---|---|---|---|---|
| R521C | FUS | 856 | TYR526 | 0.023 | 0.113 | 0.100 | 0.007 | 0.000 | 1.000 |
| R521C | FUS | 855 | PRO525 | 0.022 | 0.106 | 0.094 | -0.003 | 0.000 | 1.000 |
| R521C | FUS | 852 | ARG522 | 0.018 | 0.061 | 0.080 | 0.066 | 0.000 | 1.000 |
| R521C | FUS | 854 | ARG524 | 0.016 | 0.075 | 0.079 | 0.004 | 0.000 | 1.000 |
| R521C | FUS | 853 | GLU523 | 0.015 | 0.092 | 0.061 | 0.025 | 0.000 | 1.000 |
| R521C | FUS | 851 | ARG521 | 0.013 | 0.031 | 0.110 | 0.085 | 0.000 | 1.000 |
| R521C | TNPO1 | 819 | TNPO1 819 | 0.025 | 0.279 | -0.025 | 0.056 | 0.016 | 0.093 |
| R521H | FUS | 854 | ARG524 | 0.027 | -0.012 | 0.064 | 0.012 | 0.377 | 0.290 |
| R521H | FUS | 853 | GLU523 | 0.027 | -0.007 | 0.060 | 0.039 | 0.379 | 0.290 |
| R521H | FUS | 841 | LYS511 | 0.027 | 0.001 | 0.046 | 0.055 | 0.403 | 0.710 |
| R521H | FUS | 855 | PRO525 | 0.026 | -0.007 | 0.054 | 0.003 | 0.375 | 0.290 |
| R521H | FUS | 839 | PRO509 | 0.026 | -0.010 | 0.083 | 0.032 | 0.407 | 0.710 |
| R521H | FUS | 850 | GLN520 | 0.023 | -0.027 | 0.112 | 0.078 | 0.384 | 0.710 |
| R521H | FUS | 845 | ARG515 | 0.023 | 0.016 | 0.027 | 0.077 | 0.394 | 0.710 |
| R521H | FUS | 851 | ARG521 | 0.023 | -0.018 | 0.105 | 0.107 | 0.383 | 1.000 |
| R521H | FUS | 852 | ARG522 | 0.023 | -0.015 | 0.077 | 0.065 | 0.381 | 0.290 |
| R521H | FUS | 849 | ARG519 | 0.023 | -0.015 | 0.094 | 0.070 | 0.110 | 0.710 |
| R521H | FUS | 840 | GLY510 | 0.023 | 0.014 | 0.052 | 0.038 | 0.405 | 0.710 |
| R521H | FUS | 848 | node 848 | 0.022 | -0.009 | 0.071 | 0.108 | 0.250 | 0.710 |
| R521H | FUS | 856 | TYR526 | 0.021 | 0.005 | 0.038 | -0.008 | 0.373 | 0.290 |
| R521H | FUS | 838 | GLY508 | 0.021 | -0.034 | 0.202 | 0.141 | 0.410 | 0.710 |
| R521H | FUS | 844 | SER514 | 0.017 | 0.054 | -0.005 | 0.074 | 0.396 | 0.710 |
| R521H | FUS | 842 | MET512 | 0.016 | 0.017 | 0.059 | 0.102 | 0.400 | 0.710 |
| R521H | FUS | 843 | ASP513 | 0.016 | 0.038 | 0.012 | 0.086 | 0.398 | 0.710 |
| R521H | TNPO1 | 819 | TNPO1 819 | 0.029 | -0.215 | -0.045 | 0.013 | 0.016 | 0.081 |
| R521H | TNPO1 | 718 | TNPO1 718 | 0.029 | -0.049 | 0.023 | 0.043 | 0.024 | 0.290 |
| R521H | TNPO1 | 736 | TNPO1 736 | 0.029 | -0.091 | 0.031 | 0.030 | 0.032 | 0.274 |
| R521H | TNPO1 | 811 | TNPO1 811 | 0.029 | -0.243 | -0.049 | 0.003 | 0.052 | 0.097 |
| R521H | TNPO1 | 816 | TNPO1 816 | 0.029 | -0.263 | -0.052 | 0.017 | 0.027 | 0.081 |
| R521H | TNPO1 | 807 | TNPO1 807 | 0.028 | -0.209 | -0.028 | 0.028 | 0.031 | 0.016 |

### 3.6 Mutation-dependent interface hotspots and characterisation of dynamic pockets in TNPO1

Integrated hotspot analysis reveals distinct mutation-dependent changes in FUS-TNPO1 interface (Fig. 6). In WT, hotspot residues are distributed across TNPO1 regions K323 to D330, S402 and R441 to E455 with mutation-centre represented by R521. This system exhibits high normalised scores for betweenness centrality (0.82), path frequency (0.81), interface energy (0.83) and interface persistence (0.72), indicating the contribution of structurally connected and persistent interface. In R521C mutant, hotspot shifts towards TNPO1 residues R441 to A451 and D489 to G492. These regions show betweenness centrality and path frequency scores of 0.61 and 0.73, respectively. R521H exhibits different hotspot distributions involving TNPO1 residues I508 to Q509 and T712 to T720 with H521 positioned at the interface. Normalised scores are comparatively lower for betweenness centrality (0.49), path frequency (0.53) and binding energy (0.55). In P525L, communication is mainly retained around L525 (residues R522 to Y526) with fewer prominent connections to TNPO1. This is consistent with lower scores for betweenness centrality (0.10), path frequency (0.09) and interface energy (0.15). The hotspot distribution differs between R521C and R521H, with each mutant showing distinct TNPO1 interface regions. In contrast, P525L exhibits a reduced contribution to the integrated hotspot profile.

**Fig. 6.**
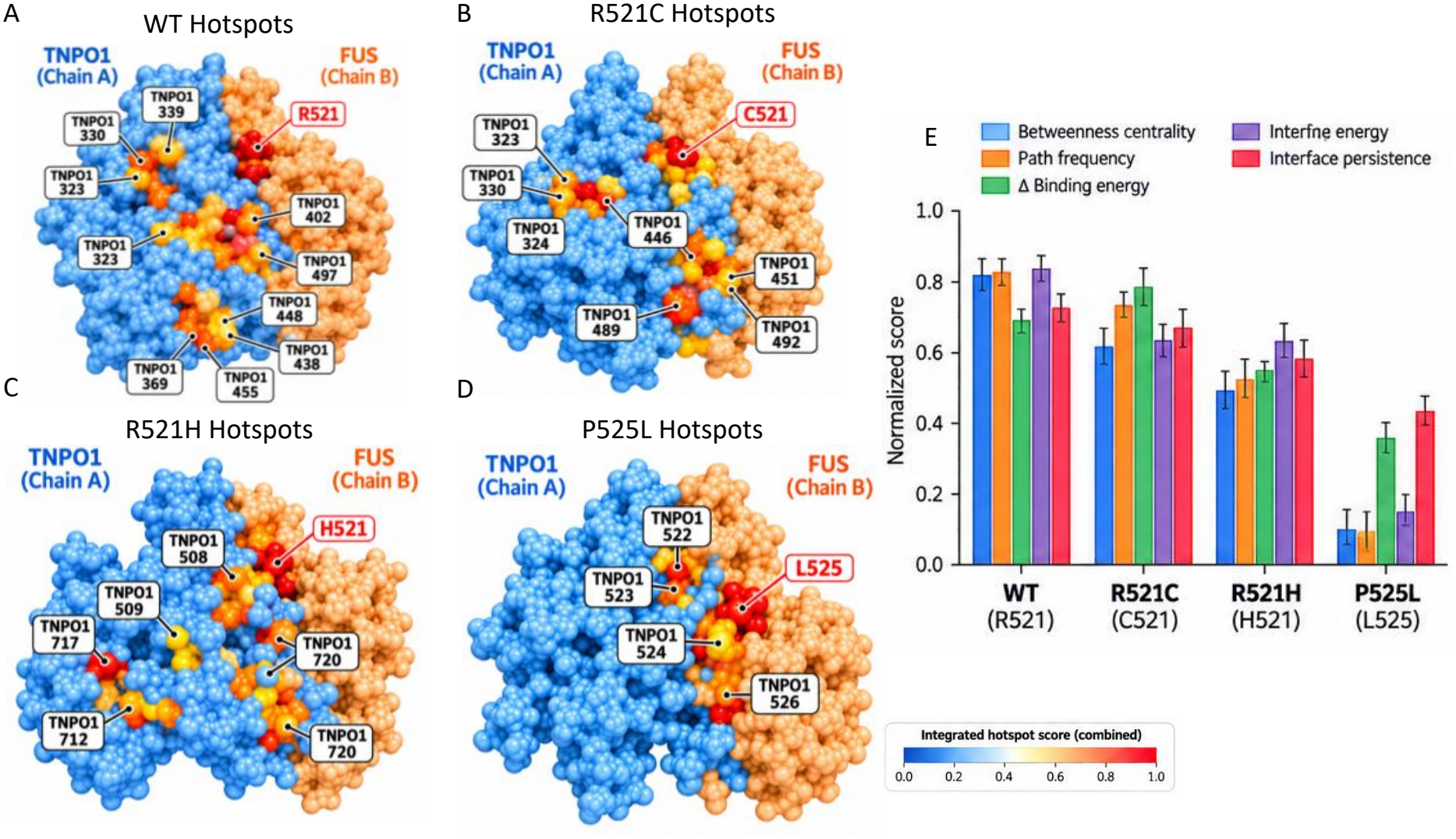
Integrated analysis of AI-derived, network, interface and energetic features for computational hotspot identification. (A) WT, (B) R521C, (C) R521H, (D) P525L and (E) Comparative normalized scores.

Two TNPO1 pockets are characterised based on their structural and physicochemical properties: R1 (residues R441-E455) and R2 (N716-T720) (Fig. 7). In case of WT and R521C, R1 pocket is adjacent to residues L522 to D526. In R521H and P525L, the R2 pocket is in the proximity of residues K518 to N520 and D489. Change in pocket accessibility demonstrates residue-specific changes across these regions. R1 shows increased accessibility in R521C and R521H relative to WT. However, R2 displays reduced accessibility in R521H and P525L. Physicochemical composition shows that hydrophobic residues form the largest fraction of the analysed pockets, followed by polar and aromatic residues. Quantitative descriptors in Table 5 reveal further differences in pocket geometry. R1 pocket is the largest in R521C with 671 grid points and 51 lining residues compared to 370 grid points and 36 lining residues in WT. R521H and P525L show smaller changes with 445 and 406 grid points, respectively. In R521H, R2 is the largest pocket (110 grid points), whereas in P525L, R2 is the smallest pocket (31 grid points). Thus, R521C has an expanded R1 pocket, R521H has a larger R2 pocket, while P525L shows a reduced R2 pocket. Combined analyses reveal mutation-specific changes in pocket shape and accessibility in TNPO1 as well as changes in structural and energetic contributions to interface hotspots.

**Fig. 7.**
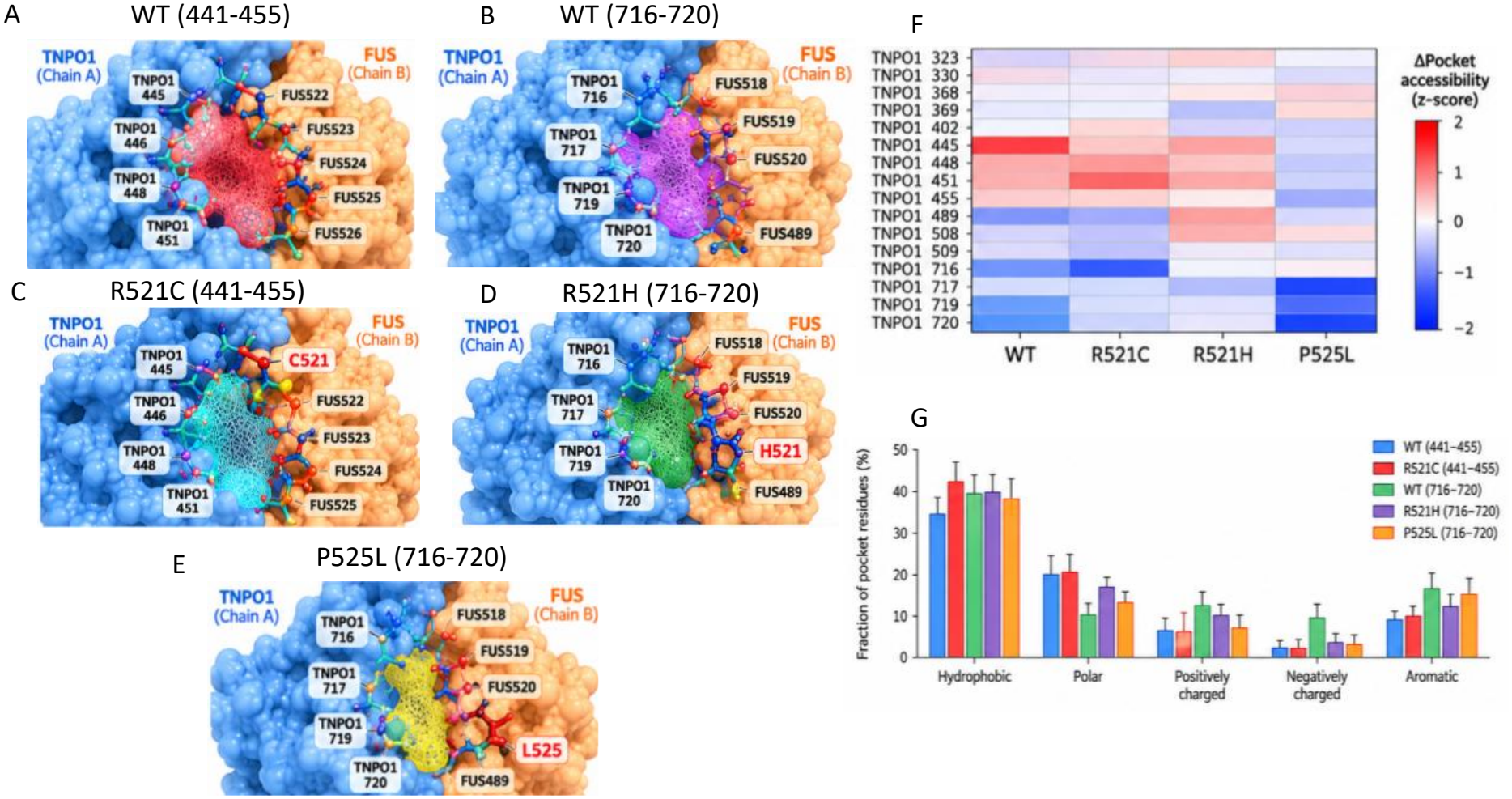
Mutation-dependent remodelling of dynamic TNPO1 pockets. (A) WT (R441-E455), (B) WT (N716-T720), (C) R521C (R441-E455), (D) R521H (N716-T720), (E) P525L (N716-T720), (F) Heatmap of pocket druggability characteristics across selected TNPO1 residues and molecular states and (G) Comparative chemical composition of the dynamic pockets.

**Table 5:** Structural and physicochemical characteristics of mutation-relevant dynamic TNPO1 pockets.

| System | Hotspot | Component | Grid points | Lining residue count | Mean Min-Distance (Å) | Min Distance (Å) |
|---|---|---|---|---|---|---|
| WT | R1_R441_E455 | 1 | 370 | 36 | 2.713 | 0.315 |
| WT | R3_I486_D496 | 3 | 117 | 18 | 2.550 | 0.208 |
| WT | R2_N716_T720 | 4 | 89 | 17 | 3.303 | 0.286 |
| R521C | R1_R441_E455 | 1 | 671 | 51 | 2.999 | 0.387 |
| R521C | R3_I486_D496 | 2 | 115 | 18 | 2.815 | 0.409 |
| R521C | R2_N716_T720 | 3 | 67 | 14 | 3.005 | 0.347 |
| R521H | R1_R441_E455 | 1 | 445 | 36 | 3.014 | 0.370 |
| R521H | R3_I486_D496 | 2 | 114 | 21 | 2.689 | 0.181 |
| R521H | R2_N716_T720 | 3 | 110 | 17 | 2.787 | 0.293 |
| P525L | R1_R441_E455 | 1 | 406 | 42 | 3.073 | 0.473 |
| P525L | R3_I486_D496 | 3 | 123 | 17 | 2.854 | 0.397 |
| P525L | R2_N716_T720 | 5 | 31 | 11 | 3.135 | 0.734 |

### 3.7 Mutation-specific docking and interaction analysis of EGCG in dynamic TNPO1 pockets

Ligand screening identifies EGCG as a potential candidate within the mutation-associated dynamic TNPO1 pockets of R521C, R521H and P525L (Fig. 8). Docking analysis shows that EGCG occupies the R1 pocket in R521C. Additionally, it binds well within the R2 pocket in both R521H and P525L. Predicted docking scores are-8.49 kcalmol-1 for R521C,-6.63 kcalmol-1 for R521H and-6.88 kcalmol-1 for P525L, indicating most favourable predicted score for EGCG in R1 pocket. Corresponding pocket coverages are 76.5%, 62.5% and 70.6%, respectively. Interaction mapping further identifies mutation-specific contacts between EGCG and surrounding residues. In R521C, EGCG is positioned near FUS residues R522 to Y526 with closest hotspot residue E444 (2.22 Å). In R521H, EGCG lies near FUS residues R518 to D520 and R522 to Y526 with closest hotspot residue I719 (2.63 Å). Similarly, in P525L, EGCG is in close proximity with hotspot residue N716 (2.66 Å). Ligand-pocket interaction analysis also reveals associations between predicted binding energy and structural interaction parameters (Fig. 8). Binding affinity shows negative correlations with contact residue (R =-0.72, p < 0.0001), pocket occupancy (R =-0.68, p < 0.0001) and buried surface area (R =-0.65, p < 0.0001). These relationships indicate that predicted binding affinities are associated with increased ligand-pocket contacts, greater pocket occupancy and larger buried surface area. Quantitative pose validation supports EGCG binding within each pocket (Table 6). In R521C, 39 out of 51 ligand atoms are located within the pocket with four hotspot contacts and 13 lining residues. In R521H, 25 out of 40 ligand atoms are located within the pocket with two hotspot contacts and nine lining residues. In P525L, 36 out of 51 ligand atoms are located within the pocket with two hotspot contacts and ten lining residues. These results identify EGCG as a potential ligand for all three mutant-associated TNPO1 pockets. R521C shows the most favourable docking score and the highest number of hotspot contacts. In R521H and P525L, EGCG adopts distinct binding poses in their TNPO1 pockets.

**Fig. 8.**
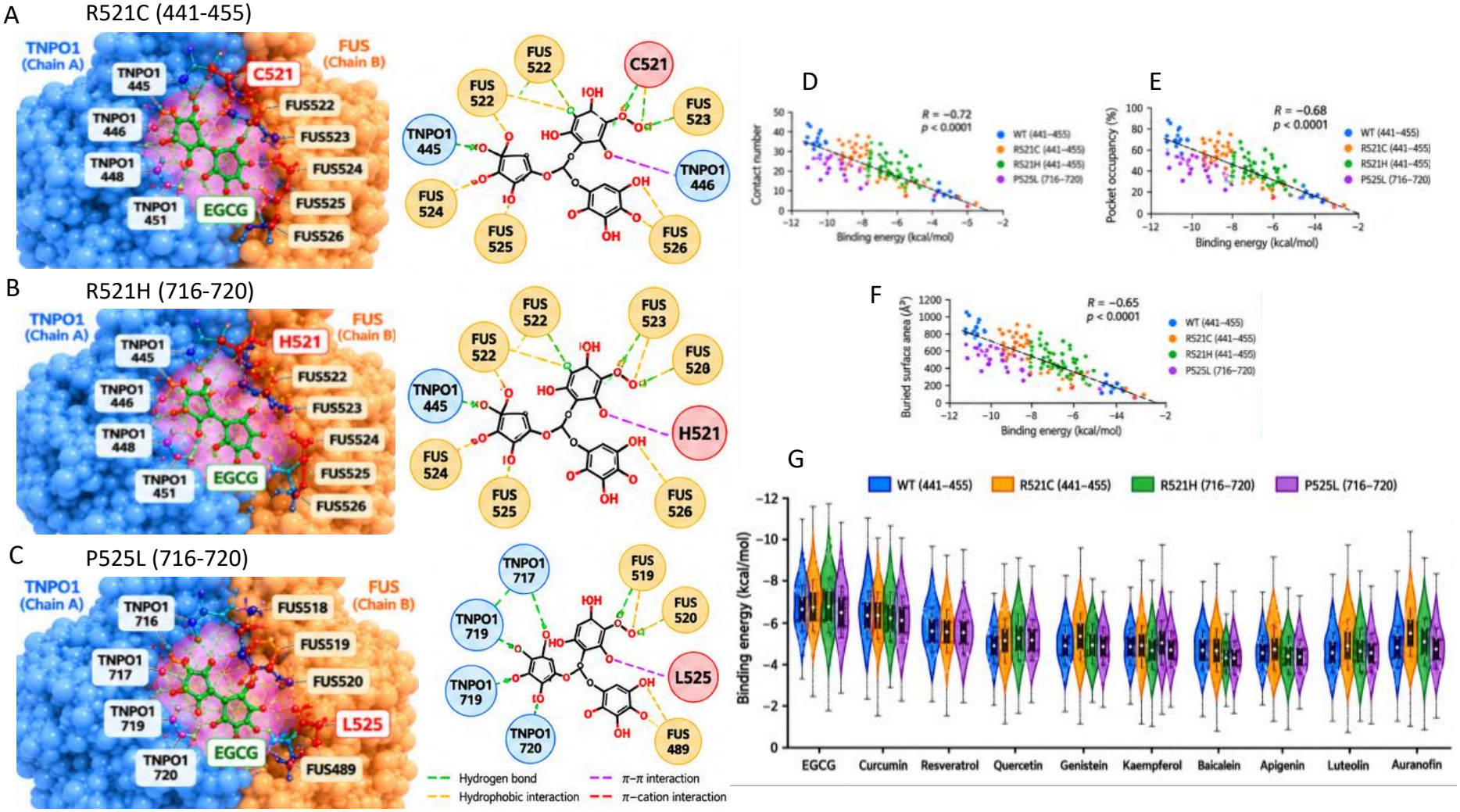
Molecular docking of selected ligands against mutation-specific dynamic TNPO1 pockets. (A) EGCG-R521C complex in TNPO1 R441-E455 pocket, (B) EGCG-R521H complex in TNPO1 N716-T720 pocket, (C) EGCG-P525L complex in TNPO1 N716-T720 pocket, (D) EGCG-R521C ligand-pocket interaction representations and docking relationships, (E) EGCG-R521H ligand-pocket interaction representations and docking relationships, (F) EGCG-P525L ligand-pocket interaction representations and docking relationships and (G) Comparative docking scores and ligand-contact characteristics.

**Table 6:** Molecular docking and pose-validation characteristics of selected ligands in mutation-specific dynamic TNPO1 pockets.

| System | R521C | R521H | P525L |
|---|---|---|---|
| Dynamic pocket | 441-455 | 716-720 | 716-720 |
| Selected ligand | EGCG | EGCG | EGCG |
| Docking score (kcal/mol) | -8.49 | -6.63 | -6.88 |
| Pocket coverage (%) | 76.5 | 62.5 | 70.6 |
| No. of lining residues | 13 | 9 | 10 |
| No. of hotspot | 4 | 2 | 2 |
| Closest hotspot | E444 (2.22 Å) | I719 (2.63 Å) | N716 (2.66 Å) |
| Pose validation | 39/51 ligand atoms in pocket | 25/40 ligand atoms in pocket | 36/51 ligand atoms in pocket |

### 3.8 Structural stability and residue-level flexibility of EGCG-bound FUS-TNPO1 complexes

Structural stability of EGCG-bound complexes is evaluated using RMSD, Rg and RMSF (Supplementary Fig. S5). RMSD shows all three complexes maintain relatively stable conformation with minimum fluctuations (1.2 nm). R521C-EGCG shows greater fluctuations between 70 ns and 120 ns. Meanwhile, R521H-EGCG shows sustained fluctuations during 200 ns to 250 ns. Whereas, P525L-EGCG displays comparatively lower RMSD. In apo complexes, RMSD profiles show relatively broad variations (Fig. 2A), reflecting differences in conformational sampling among the mutants. Following EGCG binding, RMSD remains broadly within 0.54 ± 0.34 nm (Supplementary Fig. S5A). Rg reveals differences in the compactness of ligand-bound complexes. R521H-EGCG exhibits comparatively higher Rg, fluctuating around 3.82 ± 0.10 nm. R521C-EGCG shows a gradual reduction in Rg during 200 ns to 300 ns (3.34 ± 0.13 nm). P525L-EGCG reveals comparatively lower Rg, fluctuating around 3.56 ± 0.17 nm. Rg remains comparable between the apo (Fig. 2C) and the ligand-bound complexes (Supplementary Fig. S5C), indicating that EGCG binding does not substantially alter their overall dimensions. RMSF reveals an overall reduction in residue-level flexibility. Following EGCG binding, RMSF decreases from ∼1.20 nm in apo complexes (Fig. 2D) to ∼0.35 nm in ligand-bound systems (Supplementary Fig. S5B). However, the C-terminal region shows increased fluctuations compared with apo complexes suggesting redistribution of flexibility following ligand binding. The presence of EGCG may restrict overall protein motions while inducing local conformational rearrangements in the C-terminus.

## 4. DISCUSSION

This study provides a structural basis of how ALS-associated mutations in FUS-NLS affect TNPO1 recognition. Previous studies provide a structural basis for FUS-NLS recognition by TNPO1 (Basu et al., 2021, 2022; Darovic et al., 2015; Niu et al., 2012; Z. C. Zhang & Chook, 2012). However, the extent to which individual mutations alter dynamic communication between the mutation site and the distant recognition-interface regions, and whether these changes influence ligand-binding pockets remain elusive. By integrating MD simulations, DRN analysis and ML, this study shows how FUS mutations affect the dynamic organisation of the FUS-TNPO1 complex. Our findings demonstrate that the overall FUS-TNPO1 association is maintained across WT and mutant complexes. However, each mutation introduces distinct changes in conformational dynamics and interaction patterns. Therefore, effects of R521C, R521H and P525L cannot be described solely in terms of complete interface disruption or global structural destabilisation. Instead, mutations produce distinct changes in organisation of residue-level interaction networks and dynamic coupling. This interpretation is consistent with broader understanding that molecular recognition depends on conformational flexibility and coordinated residue networks, rather than a single static structure (Basu & Bahadur, 2016; Doshi et al., 2016; Mittag et al., 2010).

### 4.1 Mutation-specific dynamic communication and molecular signatures

In the WT complex, FUS-NLS maintains communication with multiple TNPO1 interface residues. Redistribution of these communication networks is observed towards different TNPO1 regions of R521C and R521H mutants involving residues R441 to E455 and N716 to T720, respectively. P525L exhibits a distinct phenotype, in which mutation-to-interface connectivity is not consistently maintained. Intermittent loss and recovery across temporal blocks indicate that mutation may alter the recurrence and persistence of communication states rather than permanently disconnecting mutation sites from the interface. This shows that a pathway may appear in the network but may not remain active throughout the simulation (Chennubhotla & Bahar, 2007). ML analysis further supports the identified networks, showing that each of four molecular states has a distinct pattern of residue-level dynamics. The RF classifier achieves 90.62% accuracy to classify the hotspots, while SHAP analysis identifies changes in residue flexibility and correlated motion as prominent contributors for classification. Importantly, the model achieves better classification performance even without pathway-frequency features, suggesting that mutation-specific differences are also captured by other dynamic properties of the complexes (Chennubhotla & Bahar, 2007; Sethi et al., 2009). Thus, the role of ML in this study is not to establish a disease classifier but to identify and interpret molecular descriptors. Combination of these descriptors with network analysis and energetic contributions provides a more informative basis for identifying candidate hotspots.

### 4.2 Dynamic pocket remodelling and implications for ligand targeting

Integrated hotspot analysis reveals mutation-dependent redistribution of key residues within the FUS-TNPO1 interface. Mutants R521C and R521H exhibit distinct hotspot distributions across TNPO1. On the other hand, mutant P525L shows a greater distribution of hotspots around the mutated FUS region. This suggests that ALS-associated FUS mutations produce distinct hotspot distributions and alter residue-level communication within the FUS-TNPO1 complex, while preserving its overall structural integrity. These changes are accompanied by mutation-dependent remodelling of two potential ligand-binding regions in TNPO1 around residues R441 to E455 and N716 to T720. This highlights the importance of protein dynamics in identifying transient binding pockets that may remain undetected in experimentally determined static structures (Beglov et al., 2018; Bowman & Geissler, 2012; S. Zhang & Bowman, 2026). Docking study identified EGCG as a potential candidate and subsequent MD simulations demonstrated its binding within R521C, R521H and P525L. The biological relevance of EGCG is supported by previous studies reporting neuroprotective effects in SOD1-G93A ALS mouse models (Koh et al., 2006; Xu et al., 2006). Additionally, EGCG has been shown to interact with the RGG region of FUS and modulate its condensate formation in a methylation-dependent manner (Lenard et al., 2022). Additionally, it binds the recognition motif of TDP-43 and inhibits aggregation of FUS (Morando et al., 2025). These findings provide an independent biological rationale for investigating the role of EGCG in ALS-associated FUS mutations. Our results demonstrate that mutation-induced alterations in FUS-TNPO1 recognition extend beyond structural stability and direct residue interactions to involve changes in dynamic communication pathways and ligand-accessible regions. The identification of mutation-sensitive TNPO1 pockets and sustained EGCG binding provides a basis for exploring alternative strategies to modulate the molecular recognition environment of the complex. Our integrated computational framework connects residue-level communication with dynamic pocket remodelling and ligand recognition. This offers potential directions for investigating FUS-associated ALS.

### 4.3 Biological implications of nuclear import of FUS

TNPO1-mediated nuclear import is essential for maintaining the nuclear localisation of FUS. TNPO1 recognises the C-terminal PY-NLS of FUS and facilitates its transport into the nucleus through the nuclear pore complex (Dormann et al., 2010; Dormann & Haass, 2013). Impaired TNPO1 recognition can contribute to cytoplasmic accumulation of FUS, a characteristic feature of FUS-associated ALS (Naumann et al., 2018). This mislocalisation may affect the nuclear function of FUS in RNA processing, splicing and transcriptional regulation, while promoting abnormal cytoplasmic stress granule formation (Humphrey et al., 2020). In this context, our findings suggest that although ALS-associated NLS mutations do not disrupt the overall FUS-TNPO1 association, they alter the internal residue communication networks and dynamic organisation of the FUS-TNPO1 complex. The distinct communication pathways observed in R521C and R521H indicate mutation-specific alterations in the internal communication of the FUS-TNPO1 complex. In P525L, the loss of mutation-to-interface connectivity suggests a different pattern of disruption in the molecular organisation of the recognition interface. Such changes may influence the formation and conformational adaptability of the FUS-TNPO1 complex. This potentially affects the subsequent interaction of FUS-TNPO1 with the nuclear pore and transport of FUS into the nucleus. Consequently, altered molecular communication may contribute to the cytoplasmic mislocalisation of FUS. In addition, it provides a link between mutation-dependent changes in FUS-TNPO1 recognition and the potential reduction of FUS within the nucleus.

## 5. CONCLUSION

This study aims to investigate how ALS-associated FUS mutations alter structural dynamics, residue communication networks and molecular recognition of FUS-TNPO1 complex. The integrated computational approach identifies mutation-specific changes in FUS-TNPO1 interactions, communication pathways and TNPO1 binding pockets. Our results show that R521C, R521H and P525L produce distinct changes in molecular communication while largely preserving the overall structural integrity of FUS-TNPO1. Mutant R521C redirects communication towards TNPO1 residues from R441 to E455. Mutant R521H favours an alternative pathway involving residues N716 to T720. In contrast, mutant P525L exhibits temporally intermittent loss and recovery of mutation-to-interface connectivity. RF analysis further identifies flexibility and correlated-motion as prominent features distinguishing different molecular states. Integration of communication network, interface and energetic analyses identifies key mutation-associated hotspots. Dynamic pocket characterisation identifies two potential ligand-binding regions in TNPO1. R521C shows an expanded pocket from residues R441 to E455. R521H also exhibits a larger pocket expanding from residues N716 to T720. In contrast, P525L shows a smaller pocket involving residues from N716 to T720. Molecular docking identifies EGCG as a potential ligand for these mutation-associated pockets. EGCG-bound MD simulations provide insights into the structural stability and dynamic behaviour of mutant FUS-TNPO1 complexes. Therefore, our results highlight the importance of dynamic residue communication in understanding mutation-dependent protein recognition and provide a framework for investigating its effects in the nuclear import of FUS. Future experimental studies can further shed light on the functional relevance of the identified hotspots and determine whether the potential compound can modulate FUS-TNPO1 recognition and its nuclear import.

Statements & Declarations

## Acknowledgment

Author PS thank IIT Kharagpur for her fellowship and infrastructure. RPB thank IIT Kharagpur for infrastructure support and DBT, India for National Network Project.

## Supplementary Material

Available as Supplementary Fig. S1-S5 and Supplementary Table S1-S3. Competing interest

The authors have no relevant financial or non-financial interests to disclose.

## Author Contributions

RPB and PS conceptualized and designed the study. PS performed the work and analysed the results. PS and RPB performed data analysis and wrote the manuscript. Both the authors read and approved the final manuscript.

## Ethics approval

Not applicable

