## Supplementary material for "ALS-associated mutations in FUS induces disruptions in dynamic residue communication networks and ligand-binding pockets, influencing FUS-TNPO1 recognition"

for

Email ID: [r.bahadur@bt.iitkgp.ac.in](mailto:r.bahadur@bt.iitkgp.ac.in)

Ph: +91-3222-283790

Fig. S1. Comparative analysis of persistent FUS-TNPO1 interface contacts. (A) Number of persistent FUS and TNPO1 interface residues identified in WT, R521C, R521H and P525L, (B) Residue-wise contact occupancy of TNPO1 interface residues across the four systems, (C) Contact occupancy of FUS interface residues and (D) Distribution of selected persistent intermolecular contact pairs.

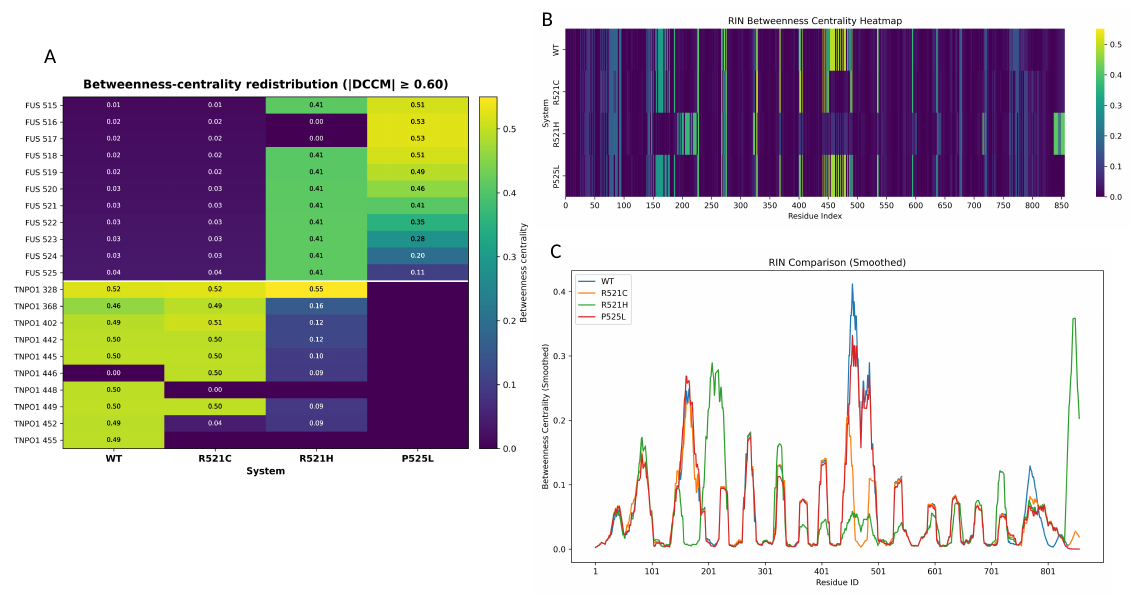

Fig. S2. Comparative analysis of residue interaction network organization and centrality. (A) Redistribution of residue betweenness centrality across WT, R521C, R521H and P525L, (B) Residue-level betweenness centrality heatmap across the four molecular states and (C) Comparative residue interaction network centrality.

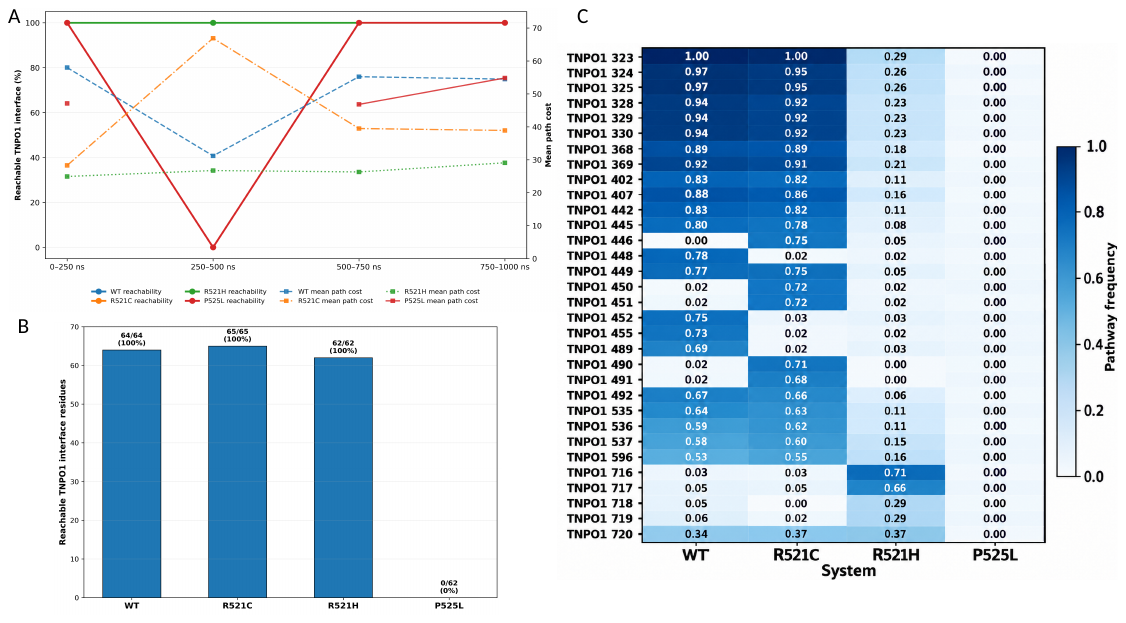

Fig. S3. Temporal analysis of mutation-to-interface dynamic communication. (A) Temporal variation in communication-network properties across four consecutive 250-ns trajectory blocks, (B) Number of reachable TNPO1 interface residues across the temporal blocks and (C) Heatmap of residue-specific pathway frequencies across WT, R521C, R521H and P525L.

Fig. S4. Interpretable machine-learning analysis of mutation-specific molecular states. (A) Overall performance of the residue-grouped RF classifier, (B) Confusion matrix for WT, R521C, R521H and P525L classification, (C) Permutation-based feature importance identifying the molecular descriptors contributing most strongly to state discrimination, (D) Classification performance across the four molecular states, (E) SHAP-based feature attribution and (F) Feature-importance ranking based on mean absolute SHAP values.

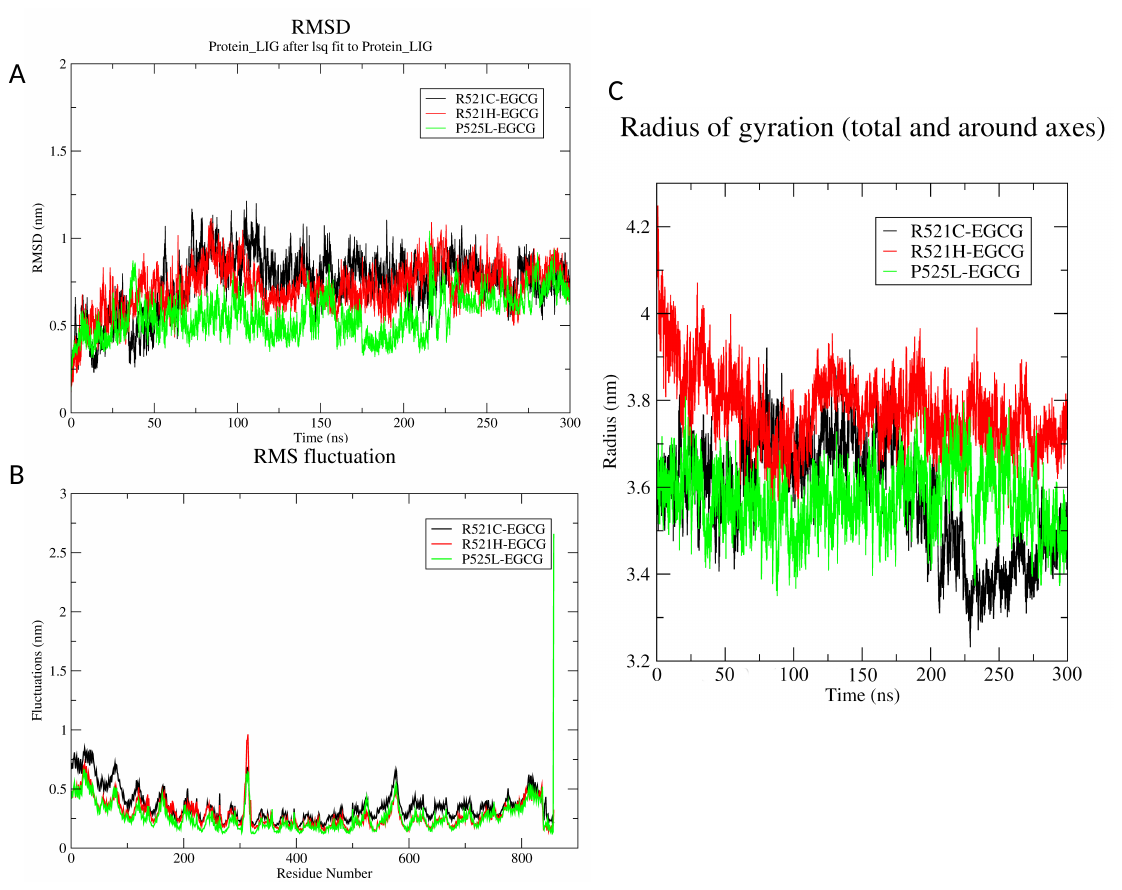

Fig. S5. Structural analysis of selected ligand-bound FUS-TNPO1 complexes during MD simulations. (A) Protein-ligand RMSD for the R521C-EGCG, R521H-EGCG and P525L-EGCG complexes, (B) Residue-wise RMSF of R521C-EGCG, R521H-EGCG and P525L-EGCG complexes and (C) Radius of gyration of R521C-EGCG, R521H-EGCG and P525L-EGCG complexes.

Table S1: Structural stability descriptors of wild-type and mutant FUS-Transportin complexes.

| Systems | RMSD | | RMSF | | Rg | |
| --- | --- | --- | --- | --- | --- | --- |
|  | Replicate 1 | Replicate 2 | Replicate 1 | Replicate 2 | Replicate 1 | Replicate 2 |
| WT | 0.80±0.16 | 0.83±0.17 | 0.79±0.33 | 0.76±0.32 | 3.69±0.09 | 3.73±0.09 |
| R521C | 0.64±0.11 | 0.70±0.11 | 0.93±0.38 | 0.89±0.37 | 3.63±0.12 | 3.65±0.12 |
| R521H | 0.75±0.16 | 0.81±0.17 | 0.74±0.29 | 0.72±0.28 | 3.78±0.12 | 3.81±0.12 |
| P525L | 0.57±0.14 | 0.63±0.14 | 0.89±0.39 | 0.87±0.38 | 3.58±0.13 | 3.61±0.13 |

Table S2: Temporal robustness of mutation-to-interface dynamic communication networks.

| System  Block | Structural edges | Dynamic edges | Components | Largest  component | Mutation node | Mutation  Component size | Interface  total | Interface reachable | Mean path | Path count |
| --- | --- | --- | --- | --- | --- | --- | --- | --- | --- | --- |
| WT  0-250ns | 1140 | 1137 | 2 | 854 | 851 | 854 | 64 | 64 | 57.98 | 64 |
| WT  250-500ns | 1145 | 1143 | 1 | 856 | 851 | 856 | 64 | 64 | 31.18 | 64 |
| WT  500-750ns | 1145 | 1144 | 2 | 854 | 851 | 854 | 64 | 64 | 55.21 | 64 |
| WT  750-1000ns | 1137 | 1134 | 2 | 854 | 851 | 854 | 64 | 64 | 54.48 | 64 |
| R521C  0-250ns | 1142 | 1140 | 1 | 856 | 851 | 856 | 65 | 65 | 28.28 | 65 |
| R521C  250-500ns | 1136 | 1135 | 2 | 854 | 851 | 854 | 65 | 65 | 66.9 | 65 |
| R521C  500-750ns | 1146 | 1145 | 2 | 854 | 851 | 854 | 65 | 65 | 39.48 | 65 |
| R521C  750-1000ns | 1147 | 1144 | 2 | 854 | 851 | 854 | 65 | 65 | 38.9 | 65 |
| R521H  0-250ns | 1154 | 1154 | 1 | 856 | 851 | 856 | 61 | 61 | 24.91 | 61 |
| R521H  250-500ns | 1147 | 1147 | 1 | 856 | 851 | 856 | 61 | 61 | 26.73 | 61 |
| R521H  500-750ns | 1149 | 1149 | 1 | 856 | 851 | 856 | 61 | 61 | 26.3 | 61 |
| R521H  750-1000ns | 1150 | 1149 | 1 | 856 | 851 | 856 | 61 | 61 | 29.07 | 61 |
| P525L  0-250ns | 1145 | 1143 | 1 | 856 | 855 | 856 | 62 | 62 | 47.09 | 62 |
| P525L  250-500ns | 1146 | 1144 | 3 | 836 | 855 | 18 | 62 | 0 | 0 | 0 |
| P525L  500-750ns | 1158 | 1156 | 1 | 856 | 855 | 856 | 62 | 62 | 46.81 | 62 |
| P525L  750-1000ns | 1152 | 1147 | 2 | 854 | 855 | 854 | 62 | 62 | 54.82 | 62 |

Table S3: Performance and feature importance of the residue-grouped RF model for mutation-state classification.

| Category | Metric / Feature | Value |
| --- | --- | --- |
| Dataset | Total observations | 3,424 |
|  | Residue groups | 856 |
|  | Molecular-state classes | 4 (WT, R521C, R521H, P525L) |
|  | Model features | 32 |
| Model | Algorithm | Random Forest |
|  | Number of trees | 100 |
|  | Maximum depth | 5 |
|  | Class weighting | Balanced |
|  | Cross-validation | 5-fold |
|  | Grouping strategy | Residue-level grouping |
| Model performance | Accuracy | 0.906 |
|  | Balanced accuracy | 0.906 |
|  | Macro-F1 | 0.905 |
| Permutation importance | ΔRMSF | 0.292 |
|  | ΔDCCM negative connectivity | 0.229 |
|  | DCCM positive connectivity | 0.057 |
|  | DCCM negative connectivity | 0.029 |
| Global SHAP importance | ΔRMSF | 0.142 |
|  | ΔDCCM negative connectivity | 0.080 |
|  | ΔDCCM positive connectivity | 0.051 |
|  | ΔRIN betweenness | 0.030 |
| Pathway-feature ablation | Features removed | Pathway-frequency features |
|  | Accuracy | 0.913 |
|  | Balanced accuracy | 0.913 |
|  | Macro-F1 | 0.912 |
